# β-1,3-Glucan, Not Chitin, Is the Ordered Component of Hard Mushroom Pulps

**DOI:** 10.64898/2026.11.29.770003

**Authors:** Satomi Tagawa, Hiroya Nakauchi, Sangho Koh, Yudai Tagawa, Hyun-Jae Shin, Henri Vanhanen, Marta Cortina Escribano

## Abstract

Hard inedible mushrooms, off-grade mushrooms and extraction residues are underused resources for bio-based, biodegradable materials. The order of such fungal materials is usually described by the crystallinity of α-chitin; the packing of β-1,3-glucan, the other structural polysaccharide of the hyphal cell wall, has rarely been analyzed. We prepared mushroom pulp films from eight species with monomitic, dimitic and trimitic hyphal systems by one aqueous route without hot water and examined them by X-ray diffraction. Seven species gave a low-angle reflection (2θ = 5.7–6.8°) that we assign to hexagonally packed β-1,3-glucan triple helices. The α-chitin 020 reflection was detected only in the three soft, monomitic species, as crystallites of 3.8–4.7 nm, and was absent or at the detection limit in the five polypores. The spacing between neighboring triple helices (the lattice constant) widened with the hyphal system, from 15.0–15.7 Å in trimitic through 15.8–16.0 Å in dimitic to 16.7–17.7 Å in monomitic species. In pulps of hard polypores, the order that diffraction detects is the lateral packing of β-1,3-glucan; little or no crystalline chitin is detected. The choice of species is a choice of the ordered component, and the order of fungal chitin–glucan materials should be read against the glucan packing.

**Synopsis:** 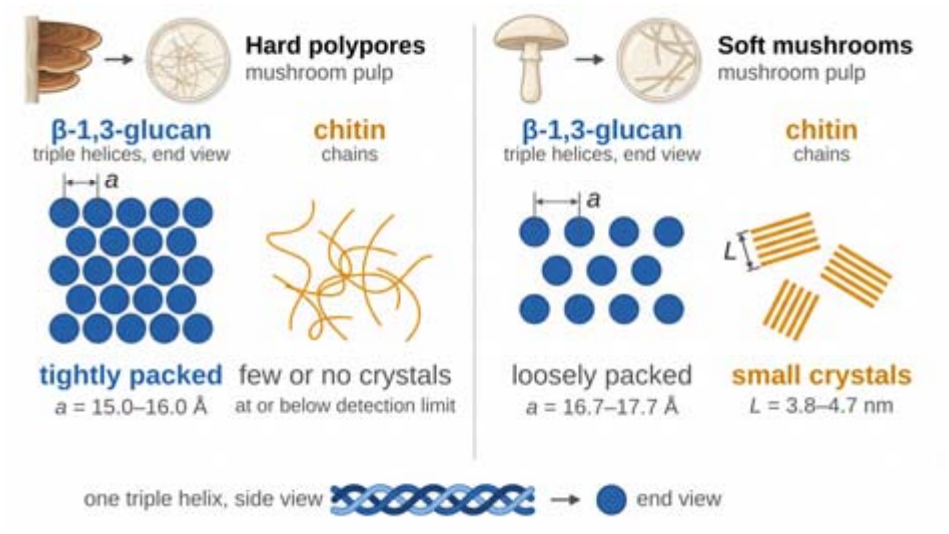

Pulps from underused hard mushrooms are ordered by β-1,3-glucan packing rather than chitin crystals, guiding feedstock choice for bio-based materials.

## Introduction

Hard mushrooms that are not eaten, off-grade mushrooms discarded during production and the residues left after hot-water extraction are underused resources. Fibrous materials made from fruiting bodies are bio-based and biodegradable, and turning these resources into materials fits a circular bioeconomy. Chitin nanopaper has been prepared from *Agaricus bisporus* (button mushroom),^1^ fungal chitin nanocrystals have a far lower global-warming potential than crustacean ones,^2^ and 22 species have been screened for the sustainability and properties of their isolates.^3^ To choose a species and a process for a given use, one needs to know which component of these materials carries the structural order of the hyphal cell wall, because properties and processing are usually inferred from that component.

The properties of a fruiting body as a material reside in the walls of its hyphae, tubular cells a few micrometers wide. The wall is commonly described as an outer, flexible part of β-1,6-glucan, mannan, α-glucan and proteins and an inner, rigid part in which a β-1,3-glucan network is covalently linked to chitin near the plasma membrane (Figure 1a).^4–6^ In this paper, order means a regular packing of polysaccharide chains that gives a reflection in X-ray diffraction. The two structural polysaccharides order in different ways. Chitin forms microfibrils that crystallize as α-chitin.^7^ Linear β-1,3-glucans such as curdlan form triple helices that pack side by side as rods in a hexagonal lattice (Figure S1), with a lattice constant of 14.4 Å in the anhydrous form^8^ and 15.6 Å in the hydrated form;^9^ the branched β-1,3/1,6-glucan scleroglucan packs more loosely, at 17.3 Å.^10^

**Figure 1.**
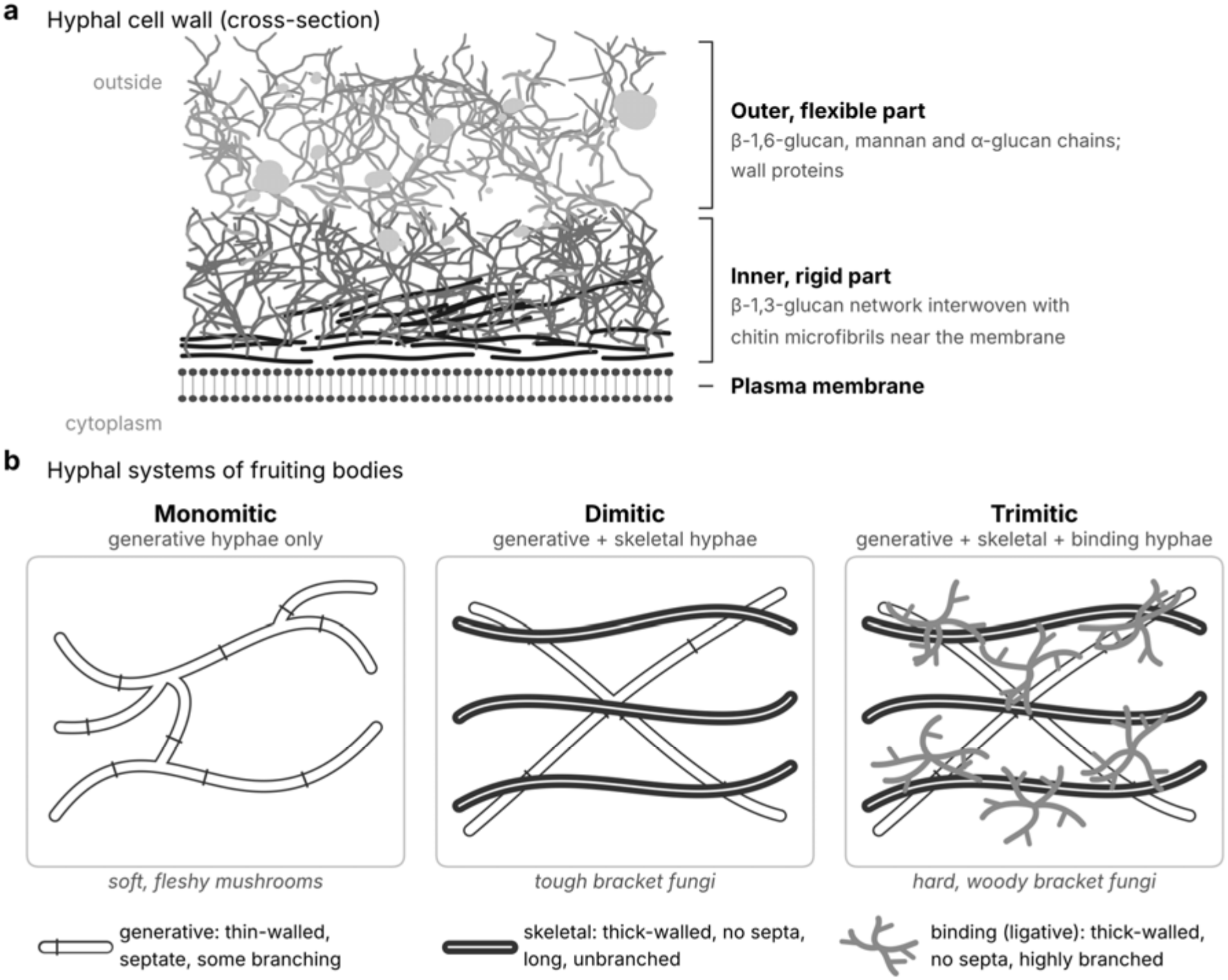
Schematic of (a) the hyphal cell wall, drawn after the model proposed for *Fomes fomentarius*,^6^ and (b) the hyphal systems of fruiting bodies, drawn after ref 12.

Fruiting bodies also differ in the kinds of hyphae they contain, the hyphal system (Figure 1b).^11^ Thin-walled, septate generative hyphae occur in every fruiting body; thick-walled, unbranched skeletal hyphae form a rigid framework; and thick-walled, highly branched binding hyphae tie the others together. Soft mushrooms such as *Lentinula edodes* (shiitake) and *Agaricus bisporus* have generative hyphae only (monomitic), whereas the tough or woody bracket fungi (polypores) also have skeletal hyphae (dimitic) or all three kinds (trimitic), and the compressive stiffness and strength of fruiting bodies increase in that order.^12^

The order of fungal materials has usually been described through chitin: the screening of 22 species calculated a crystallinity of 28–78% from the α-chitin 110 reflection, and noted a reflection near 2θ = 6° from semicrystalline glucan in ten of the isolates.^3^ Further evidence that β-1,3-glucan can be the ordered component has come from hard polypores. In *Fomes fomentarius*, the major wide-angle peak of the fruiting body was attributed to triple-helical β-1,3-glucan, and β-glucan made up 38–69% of the wall polysaccharides against 1–5% for chitin;^6^ a reflection near 2θ = 6.5° was assigned to β-glucan in fruiting-body tissue^13^ and indexed as the 100 reflection of the triple helix in mycelium.^14^ In *Trametes versicolor*, the rigid fraction of skeletal hyphae contains about 74% β-1,3-glucan and 26% chitin.^15^ In these studies the glucan reflection was noted but its spacing was not compared between species; whether the glucan or the chitin carries the order, and how this depends on the hyphal system, has not been examined.

Fungal materials are made in two ways. In the bottom-up approach, a material is grown from mycelium in culture;^14,15^ in the top-down approach, fruiting bodies that have already grown are taken apart into fibers, nanofibers or polysaccharide isolates.^1,3^ Studies of the top-down approach have increased in recent years, and the present work belongs to it. In 2023 we reported a top-down route that converts fruiting bodies into a pulp of hollow hyphal fibers in water at ambient temperature and pressure, without hot-water extraction, strong acid or organic solvent.^16^ We called the product mycelium pulp in that report and call it mushroom pulp here, by analogy with wood pulp. Pulp of *Agaricus bisporus* fruiting bodies has since been prepared with hot water and alkali and formed into leather alternatives by papermaking methods.^17^ The pulp made by our route is well suited to a study of wall structure. The hyphae remain intact as fibers, so the pulp keeps the alkali-insoluble glucan and chitin of the wall, and no heating step is used, so the packing of the glucan is not changed by heat, which unwinds and re-forms β-1,3-glucan triple helices.^18^ In seeking uses for pulps made from the resources named above, however, we found that the literature does not tell how pulps from different species differ in structure. Here we prepared pulps from eight species by this route, from soft edible mushrooms to hard polypores that must be cut with a saw, and examined their films by X-ray diffraction. We ask which polysaccharide gives the order that diffraction detects and how this changes with the hyphal system. The answer tells which species to choose for a given material, and it opens hard mushrooms, which are abundant and now left unused, as feedstocks for bio-based fibrous materials.

## Experimental Section

### Fruiting Bodies

Eight species were used (Figure 2; Table 1). Trimitic polypores: *Ganoderma lucidum* sensu lato (reishi), *Fomes* sp., cf. *F. fomentarius* (tinder fungus) and *Trametes* sp., cf. *T. versicolor* (turkey tail). Dimitic polypores: *Fomitopsis* sp., cf. *F. pinicola* (red-belted conk) and *Fomitopsis* sp., cf. *F. betulina* (birch polypore; formerly *Piptoporus betulinus*). Monomitic edible mushrooms: *Lentinula edodes* (shiitake), *Flammulina velutipes* s.l. (enokitake) and *Agaricus bisporus* (button mushroom).

**Figure 2.**
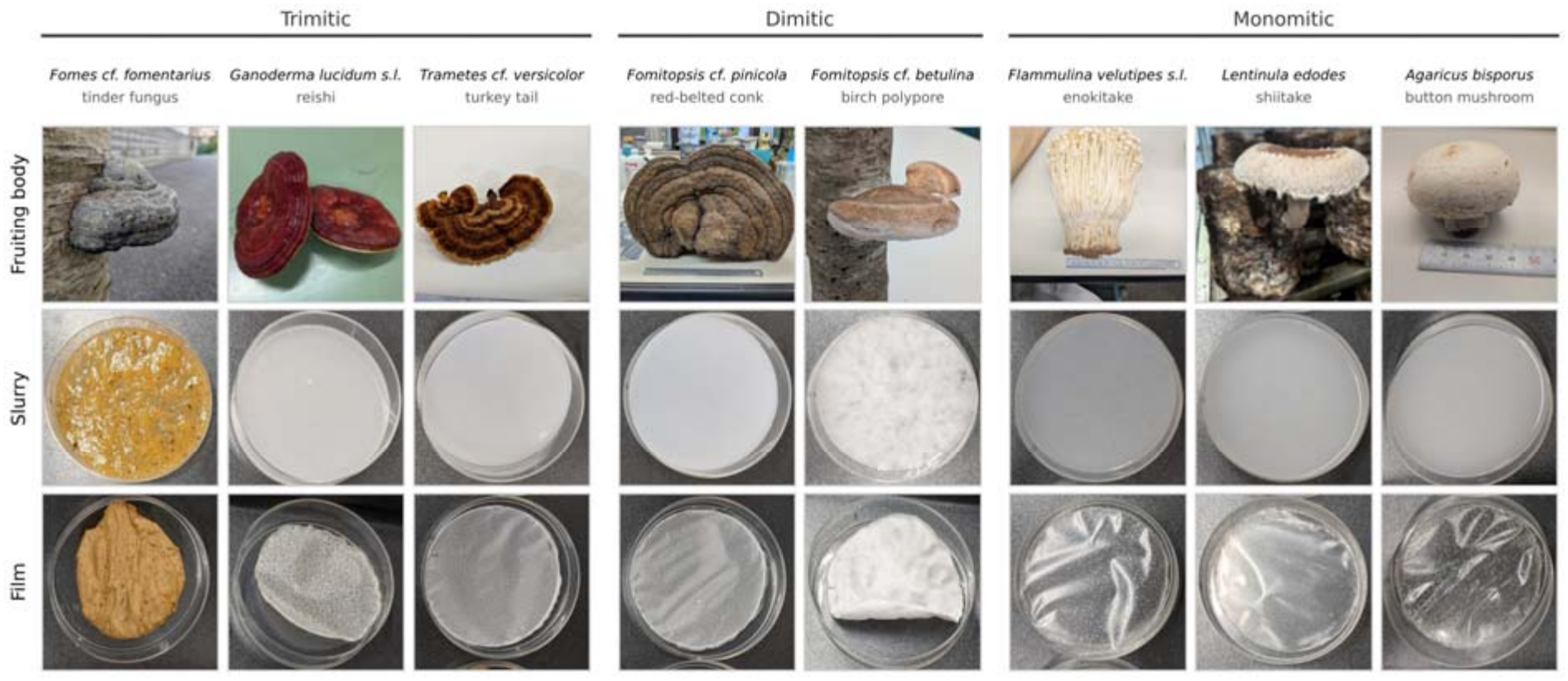
Fruiting bodies, pulp slurries and films of the eight species, arranged by hyphal system.

**Table 1.** β-1,3-Glucan 100 and α-Chitin 020 Reflections of the Pulp Films and Standards.

| Species | Hyphal system | Cycles | Glucan 100 2θ (°) | a (Å) | Chitin 020 | 020 2θ (°) | Crystallite size (nm) |
|---|---|---|---|---|---|---|---|
| *Fomes* cf. *fomentarius* (tinder fungus) | trimitic | 3 | 6.78 ± 0.05 (3) | 15.05 ± 0.11 | n.d. | – | – |
| *Ganoderma lucidum* s.l. (reishi) | trimitic | 3 | 6.64 ± 0.05 (3) | 15.36 ± 0.11 | n.d. | – | – |
| *Trametes* cf. *versicolor* (turkey tail) | trimitic | 3 | 6.52 ± 0.04 (3) | 15.65 ± 0.11 | borderline | 9.13, 9.41 (2) | – |
| *Fomitopsis* cf. *pinicola* (red-belted conk) | dimitic | 3 | 6.46 ± 0.09 (3) | 15.81 ± 0.22 | borderline | 9.15 (1) | – |
| *Fomitopsis* cf. *betulina* (birch polypore)<sup>a</sup> | dimitic | 2 | 6.37 ± 0.07 (2) | 16.03 ± 0.18 | n.d. | – | – |
| *Flammulina velutipes* s.l. (enokitake) | monomitic | 1 | 6.09 ± 0.07 (3) | 16.75 ± 0.19 | detected | 9.07 ± 0.02 (3) | 4.5 ± 0.1 |
| *Lentinula edodes* (shiitake)<sup>b</sup> | monomitic | 1 | 5.76 ± 0.06 (3) | 17.72 ± 0.18 | detected | 9.08 ± 0.12 (3) | 4.0 ± 0.3 |
| *Agaricus bisporus* (button mushroom) | monomitic | 1 | n.d. (3) | – | detected | 9.01 ± 0.09 (3) | 4.0 ± 0.2 |
| Curdlan (hydrated) | – | – | 6.46 | 15.79 | n.d. | – | – |
| Crab-shell α-chitin | – | – | n.d. | – | detected | 9.21 | 8.6 |

*Ganoderma lucidum* produced in Nagano Prefecture, Japan, was purchased online as whole fruiting bodies from Kagami Shokuhin (Japan), and the cap was used. *Fomes fomentarius* and *Fomitopsis betulina* were wild-collected in Hokkaido, Japan, and *Trametes versicolor* in Fukuoka Prefecture, Japan (washed and sun-dried after collection); all three were purchased from private sellers. *Fomitopsis pinicola* was purchased from a local market in Nagano Prefecture, Japan. *Flammulina velutipes* and *Agaricus bisporus* were purchased fresh from a supermarket, and *Lentinula edodes* grown on a sawdust-based substrate in Nagano Prefecture, Japan, was obtained as dried fruiting bodies and rehydrated in water before use. Polypores were identified morphologically and are given at genus level with the species indicated as cf. Below, each species is referred to by its binomial without the qualifiers cf. and s.l. Hyphal systems follow Corner;^11^ the skeletal hyphae of *Ganoderma* are branched skeleto-binding hyphae, and some authors treat the genus as dimitic.

### Pulp Preparation

Mushroom pulps were prepared by the aqueous route described previously^16^ (Japanese Patent Application No. 2023-113715, pending), with the alkali and peroxide steps applied sequentially. Fruiting bodies were treated with 2% NaOH and then with 30% H O under UV irradiation at ambient temperature and pressure; no hot-water extraction, strong acid or organic solvent was used. Dilute alkali generally extracts proteins and alkali-soluble polysaccharides from fungal walls and leaves the alkali-insoluble glucan–chitin complex.^5^ Hydrogen peroxide generally oxidizes and bleaches pigments such as melanin, a reaction that light accelerates.^19^ The hydroxyl radicals that it forms under UV irradiation can also oxidize other wall components and cleave polysaccharide chains, and in our earlier report the hyphae dispersed only when this step was included.^16^ The number of alkali–peroxide cycles was set by the definition of a pulp used here, a material in which the hyphae are dispersed, because only dispersed hyphae give uniform films whose diffraction is reproducible between positions (see Results and Discussion): one cycle for the three monomitic species, two cycles for *Fomitopsis betulina* and three cycles for the other four polypores. *Fomes fomentarius* retained a brown color after three cycles although its hyphae were dispersed. *Fomitopsis betulina* was bleached and its hyphae could be dispersed to a large extent, but some aggregates remained, which gave the film an uneven surface.

Pulps were disintegrated in a blender and cast at a basis weight of 50 g m⁻² in polymethylpentene Petri dishes (TPX, Sanplatec; 8.5 cm diameter) placed on a plate at 65 °C. The cast films were then dried at 85 °C for at least 6 h.

### Standards

α-Chitin from crab shell (Sigma-Aldrich) was used as the chitin standard. A curdlan standard (Sigma-Aldrich) in the hydrated triple-helical form was prepared by autoclaving a 2% aqueous suspension at 134 °C for 1 h, draining the free water, and measuring the gel on a glass plate.

### X-ray Diffraction

Diffractograms were recorded on a SmartLab diffractometer (Rigaku) with Cu Kα radiation (λ = 1.5418 Å) at 40 kV and 30 mA, a HyPix-3000 two-dimensional detector in two-dimensional (TDI) scan mode, an automatic incident slit, over 2θ = 3–35° at a step of 0.02° and 5° min⁻¹. The films were kept in a desiccator until just before measurement. Films were mounted on a metal sample holder and the sample height was aligned automatically before each scan. Each film was measured at three positions (four for *Agaricus bisporus*). One position of *Fomitopsis betulina* that lay on an aggregate and one position of *Agaricus bisporus* whose low-angle rise departed from the others were not used.

Two regions were fitted with a Gaussian on a linear baseline. The low-angle region (2θ = 4.9–7.5°; center constrained to 5.0–7.4°, FWHM to 0.05–2.5°) contains the 100 reflection of the hexagonal lattice of β-1,3-glucan triple helices.^8^ The spacing d was obtained from the fitted center 2θ by Bragg’s law (eq 1), and for a hexagonal lattice the 100 spacing gives the center-to-center distance between rods, a (eq 2).

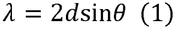

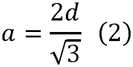

The second region (8.0–11.3°; center constrained to 8.6–9.8°, FWHM to 0.4–2.5°) contains the α-chitin 020 reflection, which reports the stacking of hydrogen-bonded chitin sheets.^7^ The noise σ was estimated within each fitting range as the standard deviation of successive differences divided by √2. A reflection was counted as detected when its fitted amplitude exceeded 3σ and neither its center nor its width lay at a boundary of the constraint; reflections with 3σ < amplitude < 5σ, or detected at one position only, are reported as borderline. The α-chitin 110 reflection near 19.3° overlaps other components and was assigned only in samples in which the 020 reflection was detected. The ordering of the lattice constant with hyphal system was tested with the Jonckheere–Terpstra exact test, with species as units. The crystallite size L, the size of the region over which the stacking is regular, was estimated from the width of the reflection by the Scherrer equation (eq 3), where β is the FWHM of the fitted reflection in radians and K = 0.9.

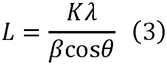

The two reflections report different kinds of order. The α-chitin 020 and 110 reflections belong to a three-dimensional crystal, and their presence is what is meant here by crystalline chitin. The glucan 100 reflection is an equatorial reflection of a hexagonal array of rods; no reflection along the helix axis was observed, so it reports the lateral packing of triple helices, a two-dimensional order. “Crystalline” is therefore used for chitin only, and the glucan is described as ordered or packed.

### Fluorescence Microscopy and Fiber Width

Pulp fibers were stained with calcofluor white (Calcofluor White Stain, Sigma-Aldrich; Calcofluor White M2R 1 g L⁻¹), diluted 100-fold with 0.05 M potassium phosphate buffer (pH 8.6) to a final concentration of 0.001% Calcofluor White M2R, for 10 min at room temperature in the dark. They were imaged with a fluorescence microscope (BX43, Olympus) with a U-FUNA mirror unit (excitation 360–370 nm, dichroic mirror 410 nm, emission 420–460 nm) using a ×40 objective (65 images; 0.0728 µm per pixel). Fiber widths were measured automatically as the distance between the half-maximum positions of the intensity profile across each fiber. For seven species one set of parameters was used for all images: the profile was sampled every 1 µm along the centerline, and the width of a fiber is the median of at least five points (Figure S2). *Agaricus bisporus* fibers are wide and often overlap, and were measured with a modified procedure: the profile was taken along the shortest chord through each centerline point, points near junctions, overlaps or touching fibers were excluded, and each run of valid points at least 3 µm long and longer than its own width was counted as one fiber; 5 of 87 such runs were excluded on visual inspection.

## Results and Discussion

### Mushroom Pulps Differ in Fiber Form

The pulps of the trimitic polypores (*Ganoderma lucidum*, *Fomes fomentarius* and *Trametes versicolor*) consisted of long, entangled hyphae of uniform width (median 3.0–5.0 µm; Figure 3), *Ganoderma lucidum* being the thinnest and most branched. The pulps of the dimitic polypores (*Fomitopsis pinicola* and *Fomitopsis betulina*) consisted of similar hyphae (median 3.7–4.9 µm), and that of *Fomitopsis betulina* also contained curved hyphae and clumps. The pulps of the three monomitic edible species (*Lentinula edodes*, *Flammulina velutipes* and *Agaricus bisporus*) consisted of shorter, wider fragments and ribbon-like pieces (median 6.5–9.1 µm) with a broad width distribution.

**Figure 3.**
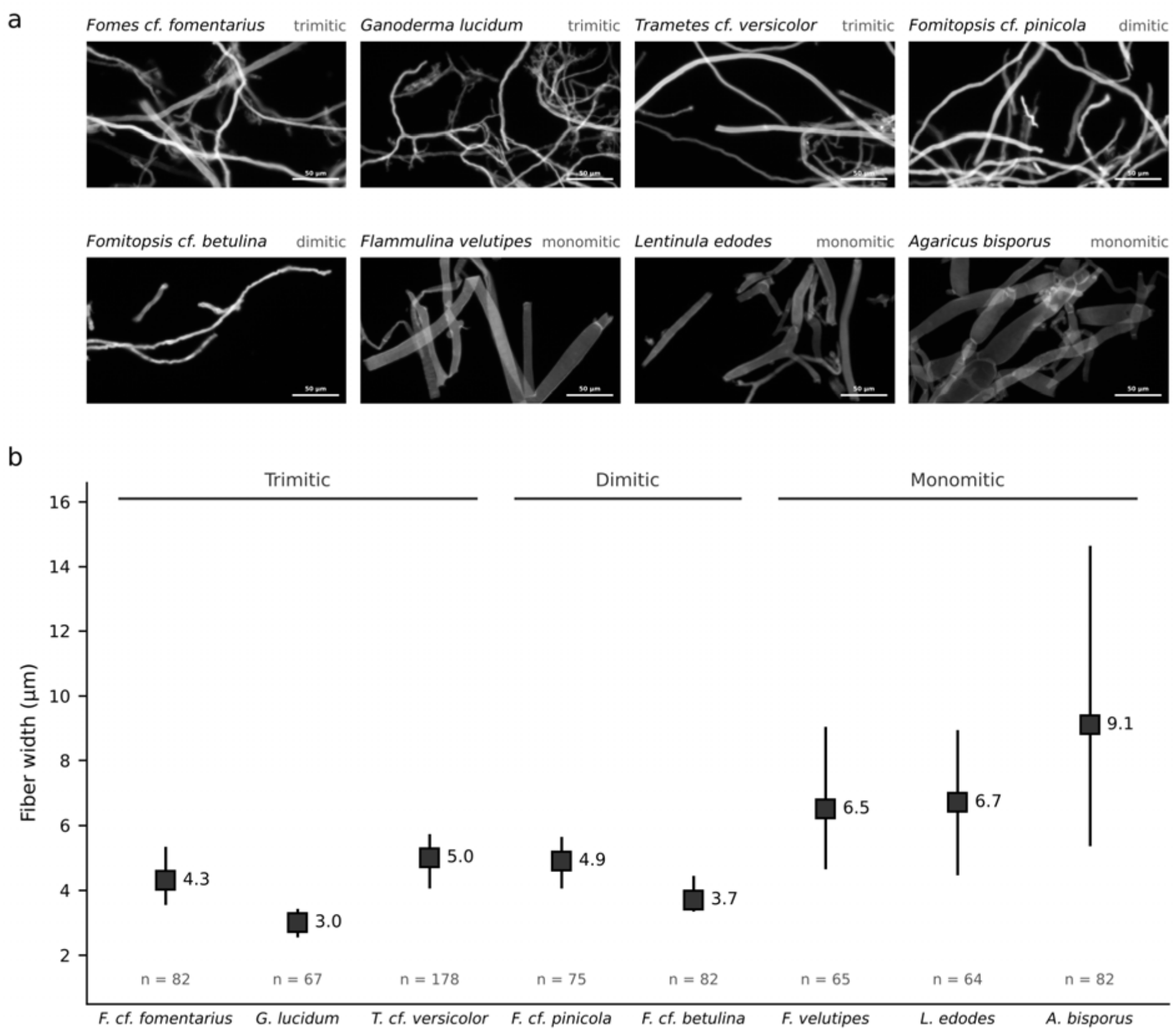
Pulp fibers of the eight species. (a) Fluorescence micrographs of fibers stained with calcofluor white (×40 objective; scale bars, 50 µm). (b) Fiber width, median and interquartile range of the per-fiber median widths (n, number of fibers).

### The Low-Angle Reflection Arises from β-1,3-Glucan Triple Helices

Figure 4 shows the diffractograms of the eight pulp films and the two standards, and Figure S3 the fitted low-angle region at every position. Seven pulps show a reflection between 5.7 and 6.8°. Four observations assign it to the hexagonal packing of β-1,3-glucan triple helices. First, the curdlan standard, a pure unbranched β-1,3-glucan, gives a reflection at 6.46° (a = 15.79 Å), close to the 15.6 Å reported for hydrated triple-helical curdlan,^9^ and the crab-shell chitin standard gives none. Second, in *Agaricus bisporus*, the pulp with the strongest chitin 020 reflection, the low-angle reflection is absent; the two reflections therefore do not arise from the same component. Third, the same reflection has been assigned to β-glucan in tissue of *Fomes fomentarius*^13^ and indexed as the 100 reflection of triple-helical β-1,3-glucan in its mycelium,^14^ and a reflection at 6.4° absent from shrimp chitin has been attributed to β-glucan in chitin extracted from *Pleurotus ostreatus*;^20^ a reflection near 6.0° was likewise reported as semicrystalline glucan in 10 of the 22 species screened.^3^ Fourth, the spacings measured here fall within the range known for β-1,3-glucan lattices, from 14.4 Å (anhydrous curdlan) to 17.3 Å (scleroglucan).^8,10^

**Figure 4.**
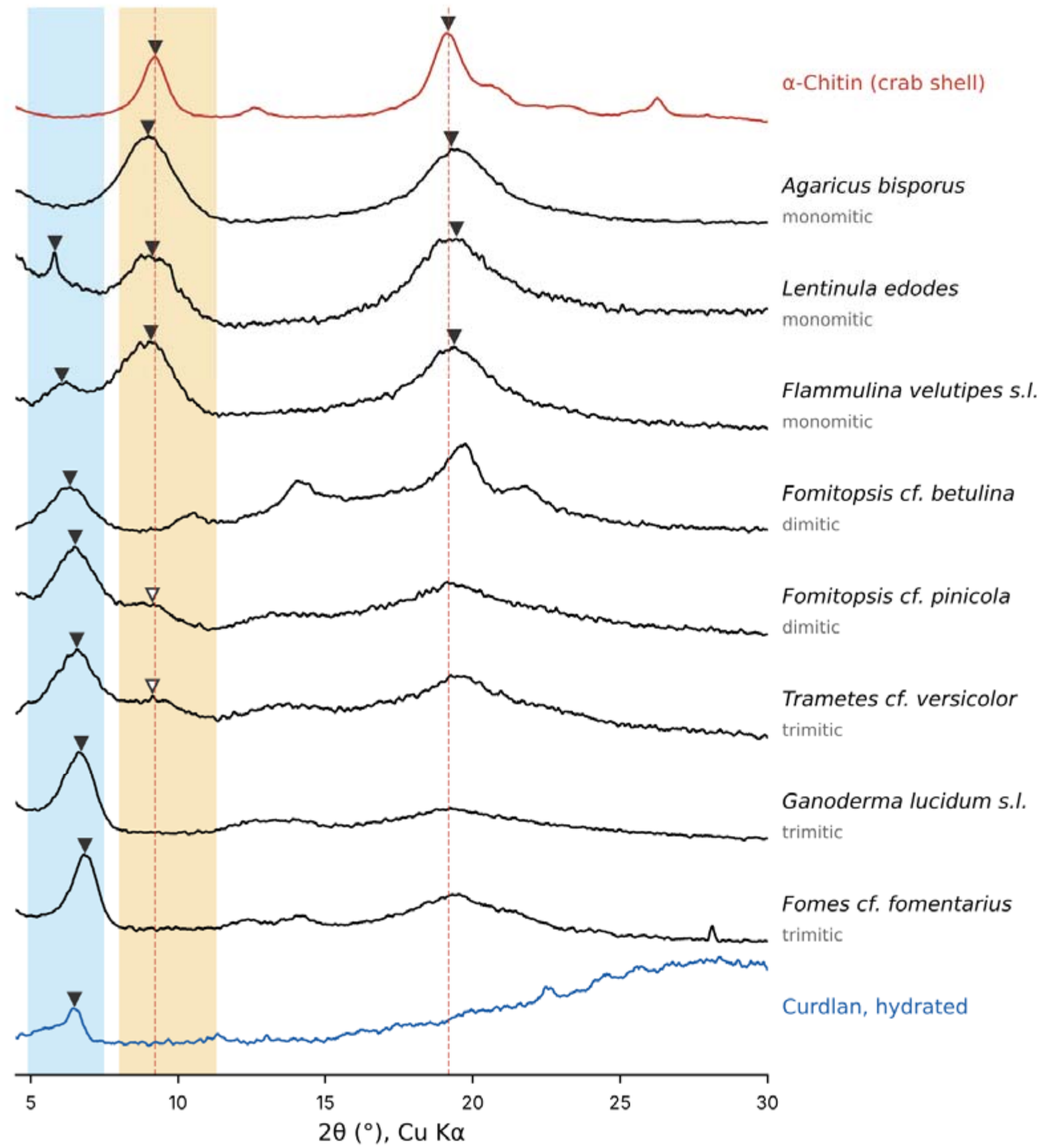
X-ray diffractograms of pulp films from eight species and of the chitin and curdlan standards. Blue band: fitting range of the β-1,3-glucan 100 reflection; orange band: fitting range of the α-chitin 020 reflection.

Dashed lines: 020 and 110 of the chitin standard. Filled arrowheads: reflections detected above 3σ, where σ is the noise of the diffractogram (110 marked only where 020 was detected); open arrowheads: borderline chitin 020 (3σ–5σ, or detected at one position only). One representative position is shown per film, the position with the highest signal-to-noise ratio of the glucan 100 reflection (for *Agaricus bisporus*, of the chitin 020 reflection); all positions are shown in Figures S3 and S4.

The reflection was reproducible between positions on the same film: the standard deviation of a over three positions was 0.11 Å for *Ganoderma lucidum*, *Fomes fomentarius* and *Trametes versicolor* and 0.18– 0.22 Å for *Fomitopsis pinicola*, *Flammulina velutipes* and *Lentinula edodes* (Table 1). *Fomitopsis betulina* was the exception. Its 100 reflection varied from 5σ to 20σ (5 to 20 times the noise) between positions while its other reflections did not, which we attribute to the incompletely dispersed aggregates in this film; its lattice constant is given as the mean of the two even positions. *Lentinula edodes* gave an unusually narrow reflection at every position (three positions; FWHM 0.14–0.37°, against 0.9–1.5° for the other species; 6–8σ) at 5.69–5.81° (a = 17.6–17.9 Å, mean 17.72 Å). The width corresponds to ordered domains of 20–60 nm, an order of magnitude larger than in the other species. Its position is close to the lattice of the branched β-1,3/1,6-glucan scleroglucan.^10^ Triple helices of β-1,3-glucans dissociate in alkali and re-form on neutralization,^21,22^ and re-formation during processing could give larger ordered domains than in the native wall. We report the *Lentinula edodes* value with this reservation.

Cycles, number of alkali–peroxide treatment cycles used to prepare the pulp; Glucan 100 2θ, position of the β-1,3-glucan 100 reflection; Chitin 020, whether the α-chitin 020 reflection was detected; Crystallite size, size of the chitin crystallites estimated from the width of the 020 reflection (Scherrer equation). Values are mean ± standard deviation over measurement positions (number of positions in parentheses); a, lattice constant (center-to-center distance of the triple helices), = 2d/√3; n.d., not detected at any position (amplitude below 3σ, where σ is the noise of the diffractogram); borderline, amplitude between 3σ and 5σ or detected at one position only. ^a^ Two of three positions; the position on an aggregate (16.44 Å) was not used. ^b^ Reflection unusually narrow (FWHM 0.14–0.37°) at all positions; see text.

### Crystalline Chitin Is Detected Only in the Monomitic Species

Figure S4 shows the 8–11.3° region at every position. The crab-shell standard gave the α-chitin 020 reflection at 9.21° (FWHM 0.93°, crystallite size 8.6 nm). It was detected at every position in *Agaricus bisporus* (8.96–9.11°; amplitude 39–55σ, three positions), *Flammulina velutipes* (9.05–9.09°; 19–29σ, three positions) and *Lentinula edodes* (8.95–9.18°; 14–23σ, three positions), and the 110 reflection was present in the same three species (19.3–19.4°). The crystallite sizes, 3.8–4.7 nm, were about half that of the crab-shell standard: chitin in these species forms crystals, but small ones.

No 020 reflection reached the detection threshold of 3σ at any position in *Ganoderma lucidum*, *Fomes fomentarius* or *Fomitopsis betulina*. *Trametes versicolor* and *Fomitopsis pinicola* were borderline (amplitude between 3σ and 5σ, or detected at one position only): the fitted amplitude was 3.0–4.2σ at two of three positions in *Trametes versicolor* and 4.1σ at one of three in *Fomitopsis pinicola*, and the remaining positions could not be fitted within the constraint. We classify these two species as borderline rather than as containing crystalline chitin.

Diffraction reports order, not presence. Chitin is a general component of fungal walls^4,5^ and has been found in polypore fruiting bodies.^6,13^ In *Ganoderma lucidum* and *Lentinula edodes* pulps prepared by the same route we have confirmed its presence by fluorescence staining with wheat germ agglutinin (WGA), a lectin specific for N-acetylglucosamine, the signal of which was removed by chitinase treatment (S. Tagawa et al., manuscript in preparation). The absence of the 020 reflection means that in *Ganoderma lucidum*, *Fomes fomentarius* and *Fomitopsis betulina* crystalline chitin is below the detection limit: the chitin is small in amount, poorly ordered, or both. Chitin that is covalently linked to β-glucan crystallizes poorly: in hyphal walls and their alkali-insoluble residues of *Schizophyllum commune* and *Agaricus bisporus* it was only weakly crystalline and became highly crystalline after acid treatment, which is thought to cleave the linkage.^5^ Such linkage may explain why the chitin of these polypores gives no reflection. Whether their chitin is scarce or poorly ordered, the order that diffraction detects in these pulps is that of β-1,3-glucan. Crystalline chitin was thus detected only in the pulps with the wider fibers (Figure 3).

### The Glucan Lattice Constant Orders the Species by Hyphal System

Figure 5 and Table 1 show the lattice constant against hyphal system. The trimitic species gave a = 15.05 Å (*Fomes fomentarius*), 15.36 Å (*Ganoderma lucidum*) and 15.65 Å (*Trametes versicolor*); the dimitic species 15.81 Å (*Fomitopsis pinicola*) and 16.03 Å (*Fomitopsis betulina*); the monomitic species 16.75 Å (*Flammulina velutipes*) and 17.72 Å (*Lentinula edodes*), with no reflection in *Agaricus bisporus*. The rods pack most closely in the trimitic species, close to the spacing of unbranched curdlan, and progressively less closely toward the monomitic species, whose spacings approach that of the branched glucan scleroglucan.^10^ Neighboring species overlap at the boundary between the trimitic and dimitic groups (*Trametes versicolor*, 15.65 ± 0.11 Å; *Fomitopsis pinicola*, 15.81 ± 0.22 Å), and we describe the ordering as a trend; with species as units it is significant (Jonckheere–Terpstra exact test, one-sided p = 0.0048).

**Figure 5.**
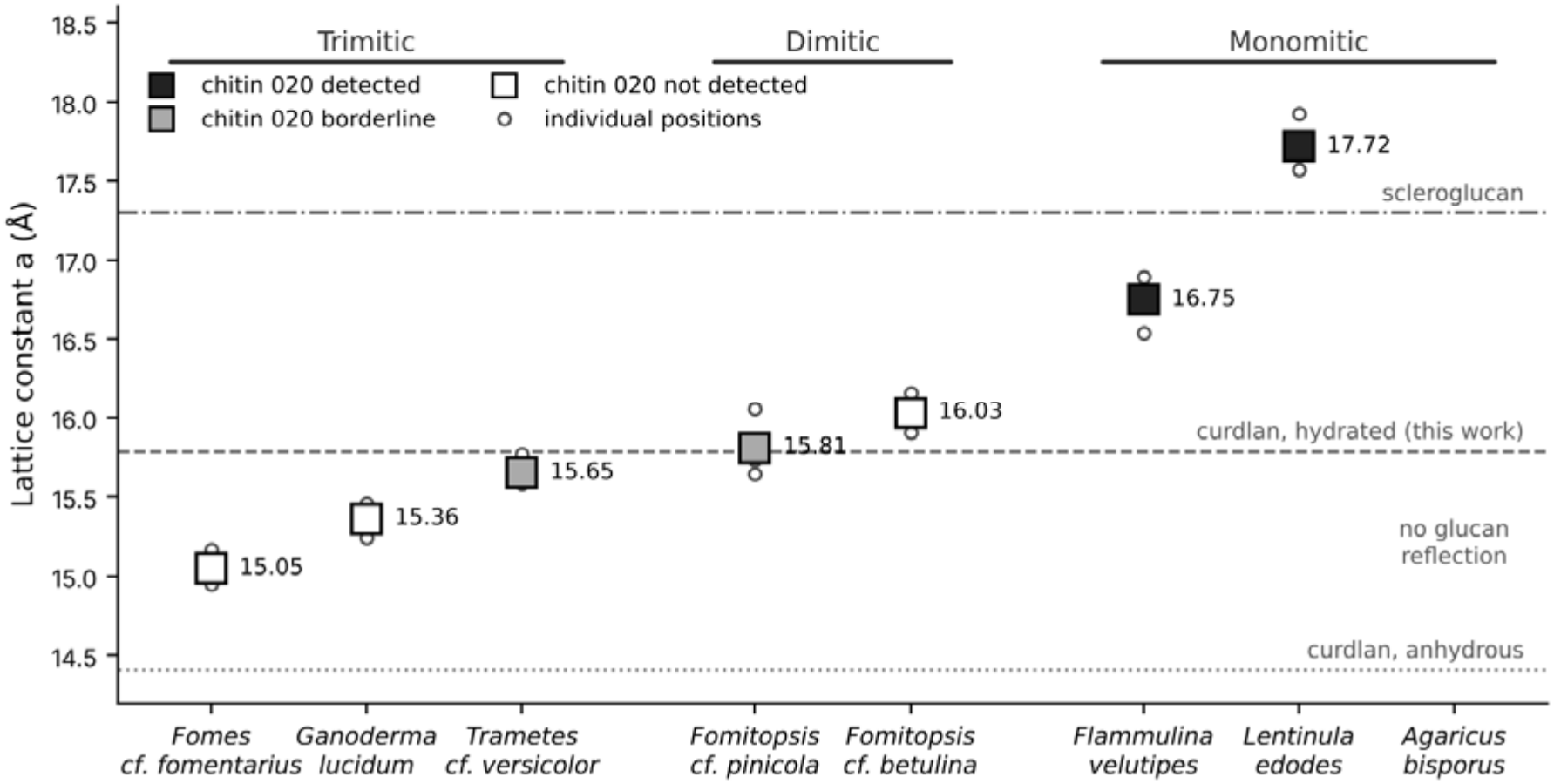
Lattice constant of the β-1,3-glucan triple-helix packing against hyphal system. Small circles: individual positions; squares: means (filled, chitin 020 detected; gray, borderline; open, not detected). Horizontal lines: hydrated curdlan (this work), anhydrous curdlan^8^ and scleroglucan.^10^

The trend runs in the same direction as two other properties. Crystalline chitin is detected only at the monomitic end (see above), and the compressive modulus and strength of fruiting bodies rise from monomitic to dimitic to trimitic, with skeletal hyphae contributing most.^12^ Hardness is not set at one level of structure: it depends on wall thickness, hyphal shape and the arrangement of hyphae as well as on the polysaccharides. Among these levels, the present result shows how the hard species differ in the packing of their chains.

### Scope: The Order Seen in Pulps

The films measured are processed pulps, not native walls. β-1,3-Glucan triple helices dissociate in dilute alkali and re-form on neutralization,^21,22^ and part of the wall glucan may have unwound in the 2% NaOH step and re-formed. Three considerations limit the effect of this on our conclusions. All eight species went through the same route, so differences between species arise from the material. The same route preserves chitin crystals in the monomitic species. And a reflection at the same position was observed in ball-milled tissue of *Fomes fomentarius*.^13^ We therefore describe the result as the order seen in pulps. In *Ganoderma lucidum*, a film prepared after one bleaching cycle gave a = 15.82 ± 0.07 Å and the film after three cycles 15.36 ± 0.11 Å, and the chitin 020 reflection was detected in neither (Figure S5).

*Fomitopsis betulina* showed additional reflections at about 10.5, 14.1, 19.8 and 21.8° that were constant between positions. They are not assigned here; a reflection near 10° in the crust of *Fomes fomentarius* has been discussed as a possible α-glucan.^13^

### A Hypothesis: Hyphal Systems Build Differently Ordered Walls

Hyphal systems were defined by Corner from the kinds of hyphae seen under the microscope.^11^ Even the generative hyphae change with the hyphal system: in cultured mycelium of three polypores, their walls thickened and stiffened from the monomitic to the trimitic species, and in *Ganoderma sichuanense* the thickened inner, rigid part of the wall appeared in cross-section as many concentric lamellae.^23^ That thickening was described as growth of a chitin layer.^23^ If the lamellated rigid wall of *Ganoderma* were built of crystalline chitin, the *Ganoderma lucidum* pulp would give the α-chitin 020 reflection; it does not, and its ordered component is the glucan. The present results add a structural dimension: across eight species, the component that carries the order and the closeness of its packing change with the hyphal system.

We propose that the hyphal systems differ in how they build an ordered wall. Generative hyphae of soft species extend quickly with thin walls; they reinforce the wall with small chitin crystals, and their glucan packs loosely, in *Lentinula edodes* at a spacing close to that of the branched glucan scleroglucan.^10^ Skeletal hyphae of polypores build thick multilayered walls in which the glucan triple helices pack closely, approaching the spacing of unbranched curdlan, and the chitin does not form detectable crystals. This is consistent with the rigid fraction of *Trametes versicolor* skeletal hyphae being dominated by β-1,3-glucan.^15^ On this view the hyphal system is not only a morphological category but reflects two ways of building a wall, and the order of the wall, read from a single low-angle reflection, is a structural trait that can be set beside microscopy in describing fruiting bodies. *Ganoderma lucidum*, whose skeletal hyphae are branched and whose hyphal system is classified differently by different authors (see Experimental Section), packs its glucan as the trimitic species do. The hypothesis can be tested on isolated hyphal types and on more species.

Whether cultured mycelium, the starting material of many fungal materials, follows the same pattern is a question for future work. In the present set of species the hyphal system changes together with two other attributes. The five polypores belong to the Polyporales and the three monomitic species to the Agaricales, so the trend can equally be read as a difference between the two orders. The species also differ in their supply of nitrogen: wood is the substrate poorest in nitrogen among those used by fungi,^24^ whereas *Agaricus bisporus* grows on compost. Chitin contains nitrogen and β-glucan does not, and in a survey of fruiting bodies the wood saprotrophs contained less nitrogen and less chitin than the soil saprotrophs.^24^ Whether the supply of nitrogen sets how much chitin a wall holds, and with it which polysaccharide carries the order, is a subject of its own.

### Implications for the Characterization and Design of Fungal Chitin–Glucan Materials

Materials prepared from fruiting bodies by alkaline routes retain the glucan. For hard polypores, which are attractive feedstocks because they are abundant, durable and rich in structural polysaccharide, the present results show that such a material contains β-1,3-glucan that is laterally ordered and little or no detectable crystalline chitin. A crystallinity index calculated against α-chitin reflections does not describe it. We suggest that materials from these species be described as chitin–glucan complexes with the ordered component identified, that the α-chitin 020 and 110 reflections be shown where fungal chitin crystals are reported, and that the low-angle region below 8°, outside the range usually scanned for chitin, be recorded.

Mushroom pulps have been blended with cotton into nonwoven fabrics^25^ and made into a face-mask prototype, in which the nonwoven containing *Flammulina velutipes* pulp reduced *Staphylococcus aureus* by more than 99%;^26^ partial conversion of chitin to chitosan during the alkali step has been suggested for these pulps.^25^ The present results give a basis for the design of such materials (Figure 6). The choice of species fixes which polysaccharide carries the order: polypore pulps combine closely packed glucan, little or no crystalline chitin and thin, uniform fibers, whereas pulps of edible species combine small chitin crystals, loosely packed glucan and wider fibers. The properties of fungal materials are known to depend on the species and growth conditions;^27^ the hyphal system is a practical criterion for selecting feedstocks, and the lattice constant a simple index for comparing feedstocks and processing conditions. Because one mild aqueous route converted fruiting bodies of every hardness examined into pulp, the same comparison can be extended to other species.

**Figure 6.**
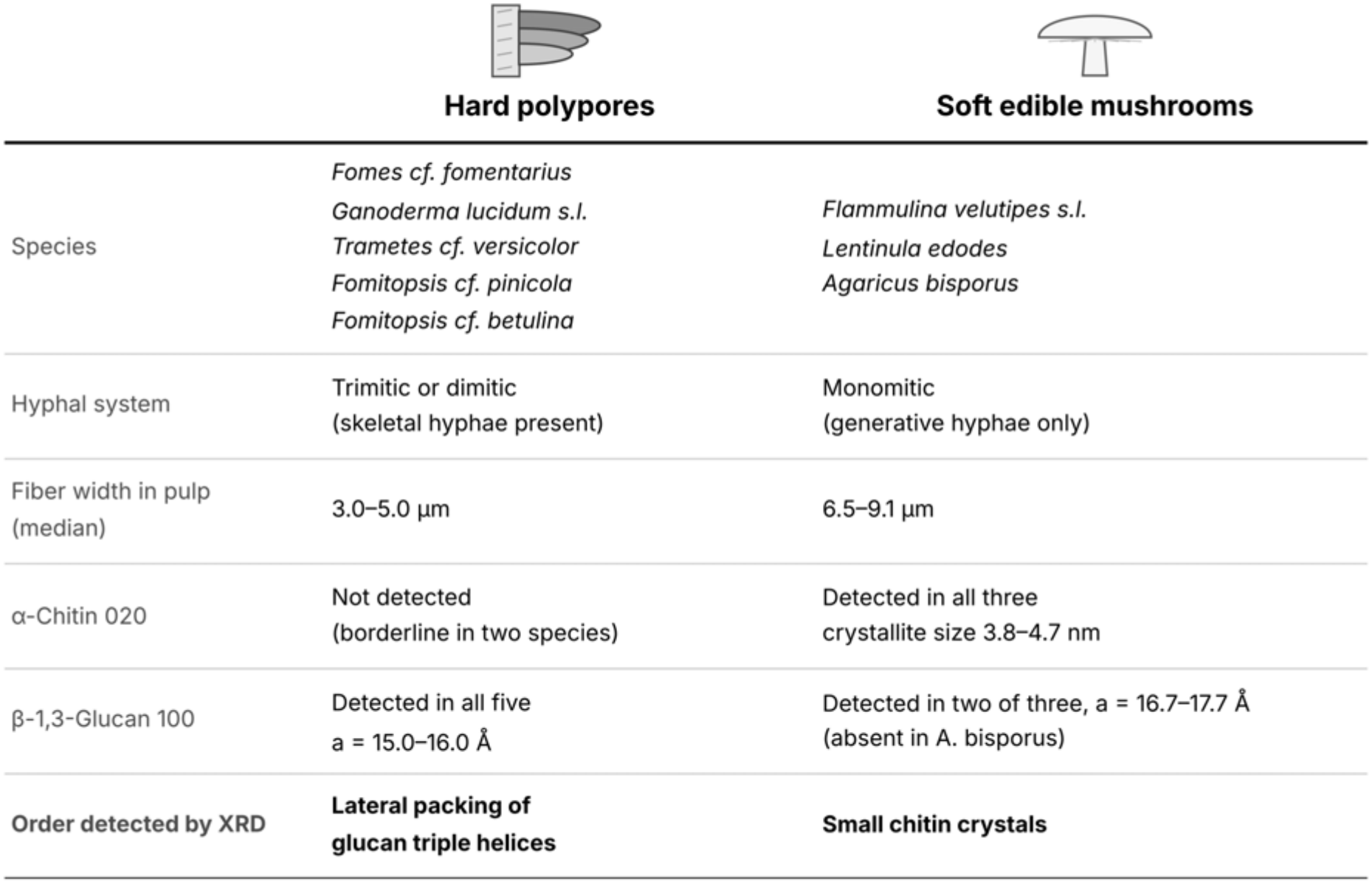
Summary of the pulps of hard polypores and soft edible mushrooms: species, hyphal system, fiber width, the α-chitin 020 and β-1,3-glucan 100 reflections, and the order detected by X-ray diffraction.

The same reading bears on how fungal walls are opened. In the enzymatic processing of mushrooms for food and in the preparation of protoplasts, the wall is degraded with chitinases and glucanases. Knowing which polysaccharide is ordered in a given species indicates which enzyme has the harder task, and the present results suggest that the choice of enzymes, like the choice of a pulping route, should take the hyphal system into account.

Fungal materials are hierarchical: polysaccharide chains, the side-by-side packing of the chains, nanofibers in the wall of a hypha,^1^ the fibers of a pulp, and the films and laminates assembled from them. This work describes one of these levels, the packing of the chains. Properties also depend on how the levels above it are organized; sheets derived from *Agaricus bisporus*, for example, have been laminated with glycerol into a tough, leather-like material.^28^ Knowing the ordered component of each pulp turns it into a design choice: closely packed β-1,3-glucan or small chitin crystals can be selected with the species, and the organization of the higher levels can be selected according to the intended use. Fungal materials thus become designable at more than one level. Relating the packing described here to the nanofibers, and designing the higher levels, are the next subjects.

## Conclusions

In mushroom pulp films from eight fungal species, a low-angle reflection from the lateral packing of β-1,3-glucan triple helices was present in seven species, and its lattice constant widened from trimitic to dimitic to monomitic species. The α-chitin 020 reflection was detected only in the three monomitic species, with crystals about half the size of those in crab shell; in the five polypores little or no crystalline chitin was detected. In the pulps of hard polypores, the order that diffraction detects is therefore the packing of β-1,3-glucan. We propose that the hyphal systems differ in how they build an ordered wall; in the present species the hyphal system changes together with the fungal order and the supply of nitrogen, and these readings remain to be separated. For materials, the choice of species is a choice of the ordered component, and the lattice constant read from one low-angle reflection is an index for comparing feedstocks and process conditions. Hard mushrooms, abundant and now left unused, thereby become feedstocks whose molecular order is known. Organizing the levels above the chain packing, from nanofibers to films and laminates, is the next step toward bio-based materials designed at more than one level.

## Supporting Information

The Supporting Information is available free of charge. Schematic of the β-1,3-glucan triple helix and the meaning of the lattice constant; procedure for the automatic measurement of fiber width; fitted β-1,3-glucan 100 and α-chitin 020 regions at every measurement position; diffractograms of *Ganoderma lucidum* pulp films after one and three alkali–peroxide cycles (PDF)

## Author Contributions

S.T.: conceptualization, pulp and film preparation, fluorescence microscopy, XRD measurement and analysis, writing. H.N.: sample preparation, preliminary XRD experiments. S.K.: *Lentinula edodes* pulp preparation. Y.T.: spectral analysis, image analysis. H.-J.S.: discussion from the viewpoint of material applications of mushroom pulp. H.V. and M.C.E.: preparation of samples for preliminary experiments. All authors discussed the results and approved the manuscript.

## Notes

The authors declare the following competing financial interest: Shinshu University has a pending patent application (Japanese Patent Application No. 2023-113715, under examination) on the pulp preparation method.

## Acknowledgments

We thank Grow up farm (Minamiminowa, Nagano, Japan) for providing dried *Lentinula edodes*. This work was supported by the Konno & Restar Foundation through its FY2025 Research Grant for Young Researchers (No. 2025-02-005). The X-ray diffraction measurements were carried out with a shared instrument of the Instrumental Research Division (Nagano Branch), Research Center for Advanced Science and Technology, Shinshu University. Claude (Anthropic) was used to assist with drafting and editing the text and with the drawing of the graphs and schematic illustrations. The initial versions of the scripts for data and image analysis were written with Claude and were then checked and refined by Y.T. The authors reviewed all content and take full responsibility for it.

