## Supporting Information for "β-1,3-Glucan, Not Chitin, Is the Ordered Component of Hard Mushroom Pulps"

[*]E-mail: tagawa_s@shinshu-u.ac.jp


Number of pages: 6 (S1–S6)

Number of figures: 5 (Figures S1–S5)

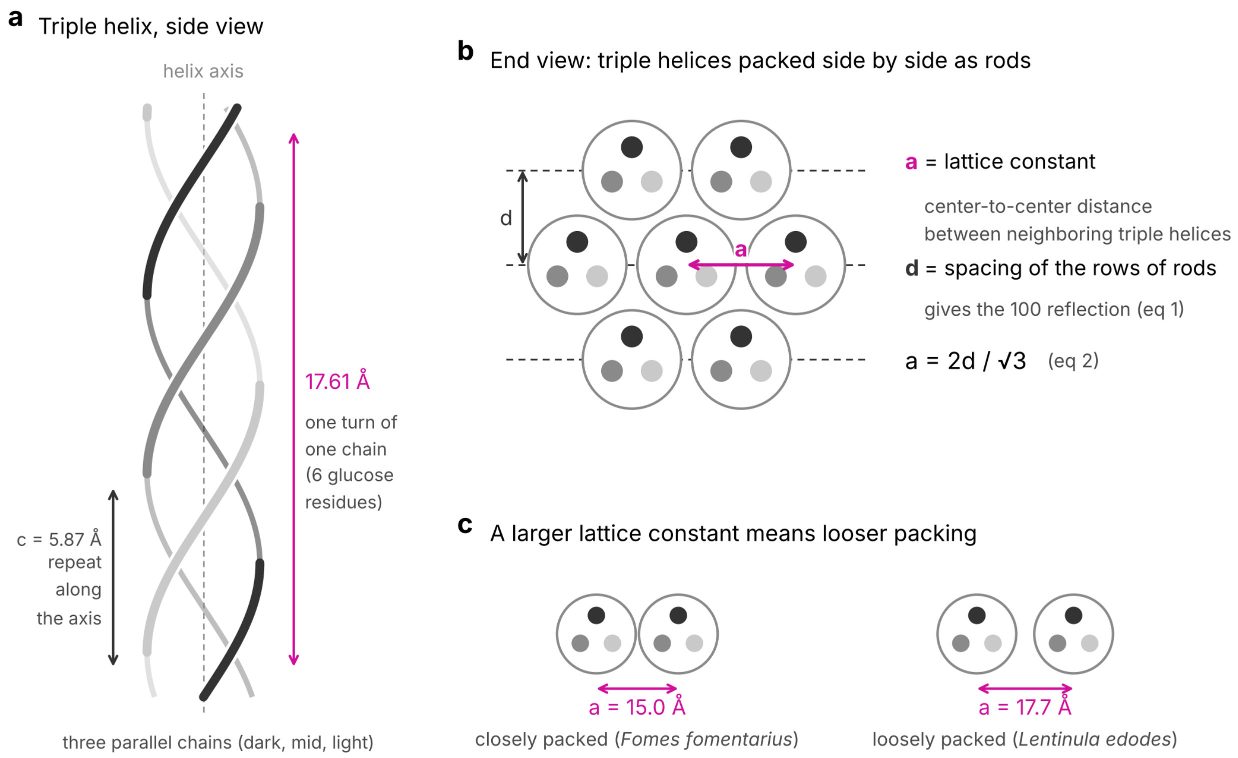


**Figure S1.** The β-1,3-glucan triple helix and the meaning of the lattice constant. (a) Side view of the triple helix; dimensions for anhydrous curdlan from Deslandes et al. (*Macromolecules* 1980, 13, 1466–1471). (b) End view of triple helices packed side by side as rods in a hexagonal lattice: the lattice constant a is the center-to-center distance between neighboring helices, and d is the spacing of the rows of rods that gives the 100 reflection. (c) A larger lattice constant means looser packing; the two values are the extremes found in this work.

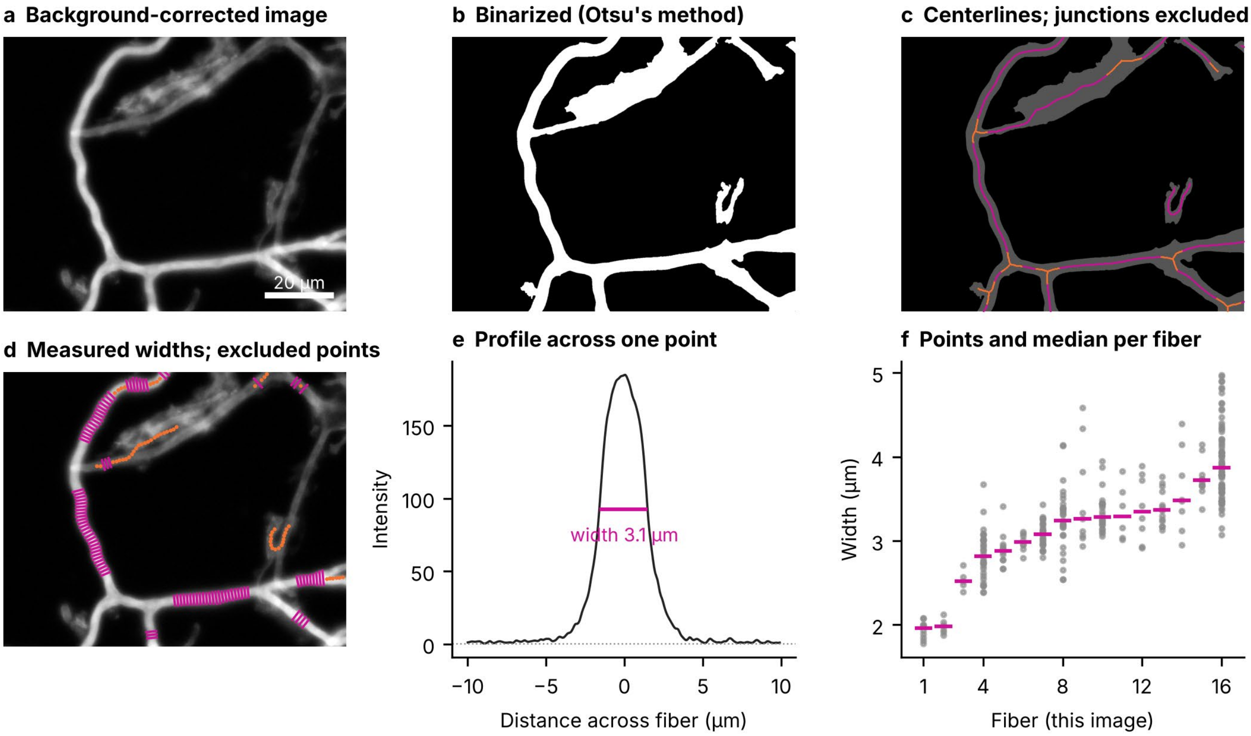


**Figure S2.** Automatic measurement of fiber width, shown for one image of *Ganoderma lucidum* pulp. (a) Background-corrected image. (b) Binarized image. (c) Centerlines (magenta) after exclusion of junctions (orange). (d) Measured widths (magenta lines) and excluded points (orange). (e) Intensity profile across the fiber at one point, with the width between the half-maximum positions of the two edges. (f) Widths at individual points (gray) and the median of each fiber (magenta).

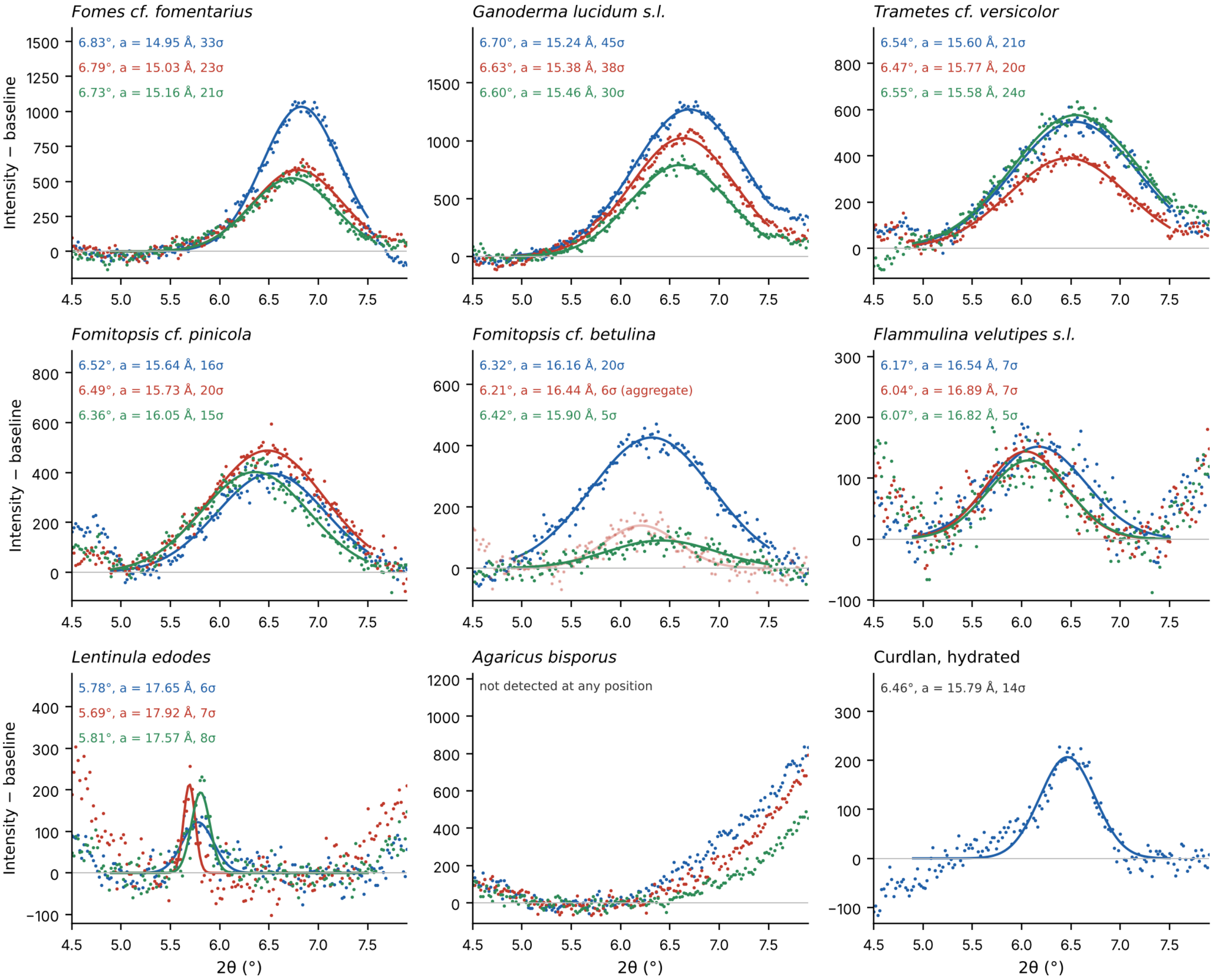


**Figure S3.** The 4.5–7.9° region after subtraction of the fitted linear baseline, with the fitted β-1,3-glucan 100 reflection at every measurement position (colors). *Fomitopsis betulina*: the position on an aggregate is shown faded.

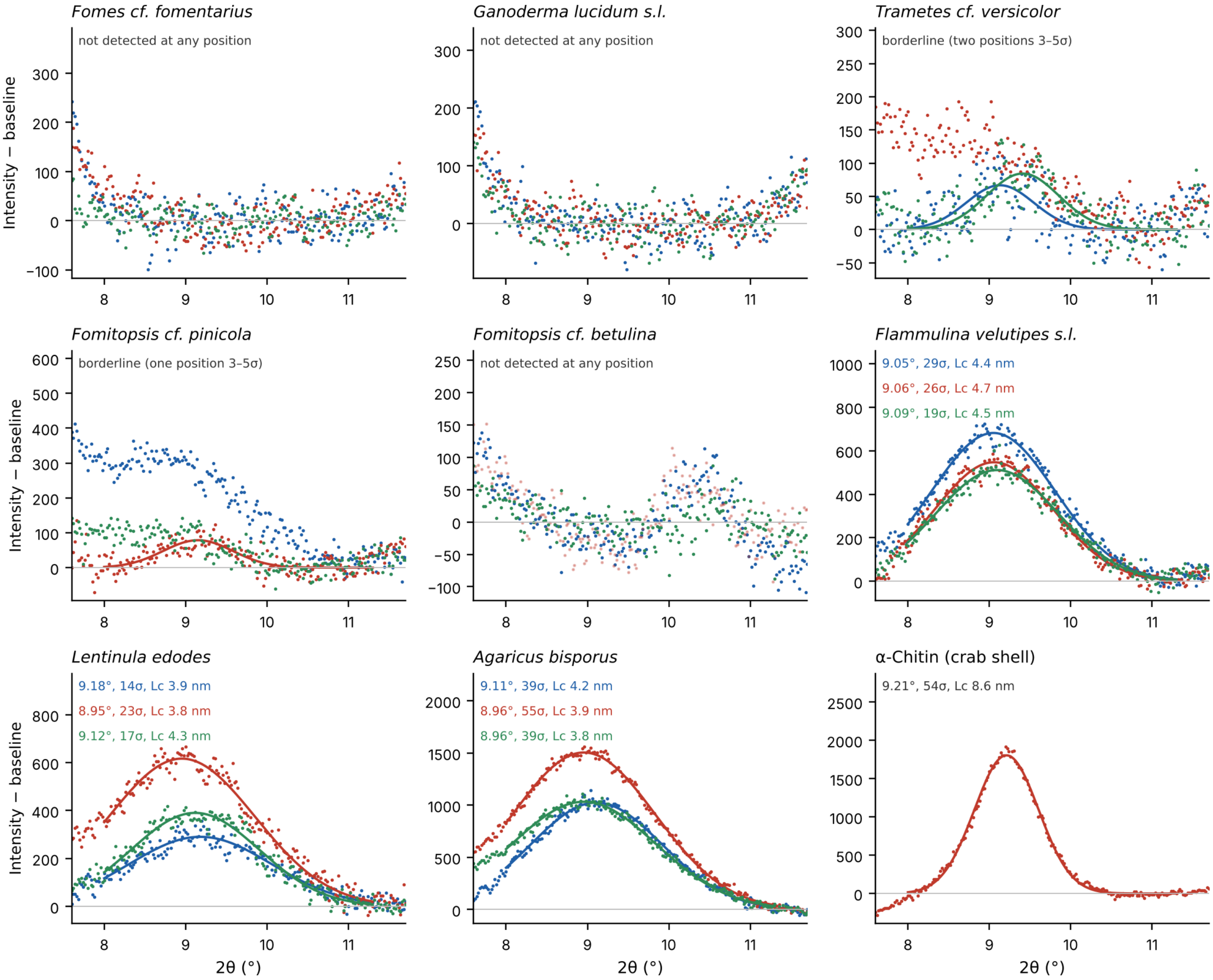



**Figure S4.** The 7.6–11.7° region with the fitted α-chitin 020 reflection at every measurement position; fits are drawn only where the reflection was detected.

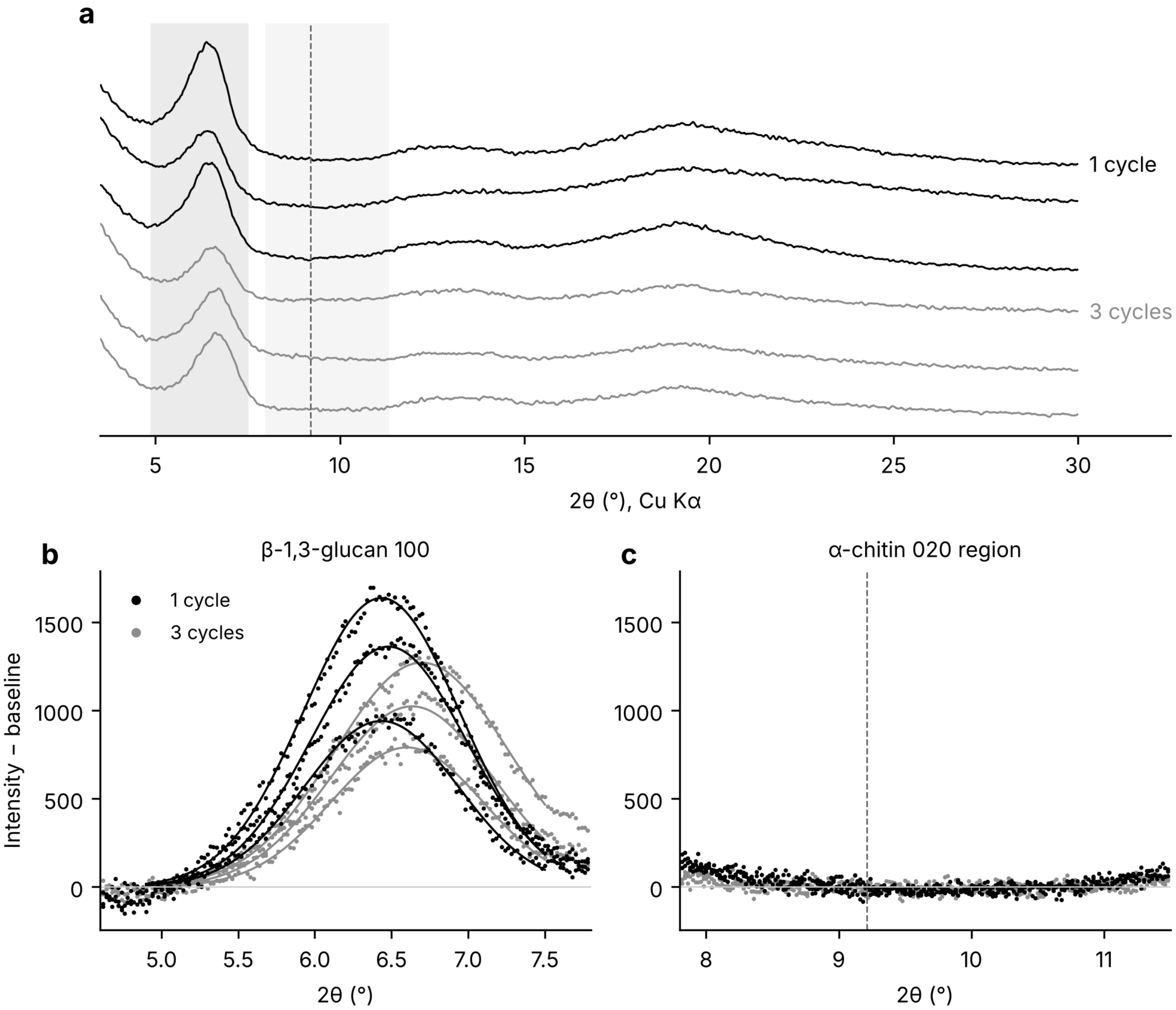


**Figure S5.** *Ganoderma lucidum* pulp films after one and three alkali–peroxide cycles, three positions each. (a) Diffractograms; bands, fitting ranges of the β-1,3-glucan 100 and α-chitin 020 reflections; dashed line, 020 of the chitin standard. (b) Low-angle region after subtraction of the fitted baseline, with the fitted β-1,3-glucan 100 reflection. (c) The α-chitin 020 region.
